# Steering protein language models at single-residue resolution accelerates low-*N* protein engineering

**DOI:** 10.64898/2026.12.11.773280

**Authors:** Aaron L. Feller, Isa Madrigal Harrison, Phillip R. Woolley, Daniel Gutierrez, Emily Fisher, Andrew D. Ellington, Claus O. Wilke

**Author notes:** Contributing authors.

## Abstract

The central challenge in protein engineering is navigating the immense space of possible amino acid sequences to identify rare, function-improving variants. While deep learning has accelerated this search, adapting foundation models to predict beneficial mutations for specific engineering campaigns remains difficult, as models tend to either overfit to existing data or average out site-specific information when regressing against mean-pooled sequence representations. Here, we avoid both failure modes via a novel, regularized dynamic-margin ranking objective that is particularly effective under data-sparse conditions. Our method, named SMITEpro, achieves up to 4.6-fold top-1% enrichment across 106 deep mutational scanning assays, outperforming the prior state-of-the-art sequence-level regression model, EVOLVEpro (3.2-fold). Ensembling SMITEpro with EVOLVEpro further improves discovery of top mutants with a 5.5-fold enrichment. In a prospective experimental campaign, we use this method to engineer a natural catalyst, HpaB, for increased L-DOPA production, evaluating 119 novel amino acid substitutions across six progressively mutated backgrounds. Experimental validation shows a 23.5% hit rate, where several novel mutations match or exceed previously measured variants, ultimately achieving a 42.5-fold improvement over wild-type. A post-hoc analysis suggests that experimental failure is often due to loss of thermodynamic stability, which, when considered, elevated the hit rate to 40.0%. In summary, we believe that the combination of SMITEpro, EVOLVEpro, and stability filtering sets a new standard for protein engineering under data-sparse conditions.

## Introduction

Proteins execute the complex biochemical tasks that sustain living systems. However, natural evolution has optimized them for organismal survival rather than industrial or therapeutic goals. Adapting a protein for human applications therefore requires modifying its sequence to improve a target function, typically through directed evolution or rational engineering [1–4]. The search space is vast, with 20 possible amino acids at each position and optimization often requiring multiple mutations, making exhaustive screening prohibitive [5, 6]. Consequently, the field has begun using computationally guided methods that prioritize variants before experimental testing, utilizing active learning and low-*N* pick-and-validate loops [7, 8].

Despite substantial progress in machine learning methods, predicting mutational effect remains a challenge [9, 10]. Recent advances in protein language models (pLMs) [11–17], structural modeling [18, 19], and multimodal architectures [20–24] have substantially improved zero-shot variant effect prediction. While these zero-shot predictions offer a useful starting point, they still face inherent limitations when applied to practical engineering objectives [25, 26]. Currently, the prevailing strategy for low-*N* engineering combines pretrained pLM representations with supervised regression, as exemplified by EVOLVEpro and related methods [27–30]. However, these approaches typically rely on globally pooled sequence embeddings, collapsing rich per-position representations into a single vector. This compression reduces the signal attributable to a single point mutation, obscuring local mutation effects. Conversely, end-to-end fine-tuning of large foundation models on small datasets is prone to overfitting [31].

To overcome these limitations, we have developed SMITEpro (Site-Masked Inference Tuning for Engineering Proteins), which reframes protein optimization as a model alignment problem. Rather than collapsing sequences into global embeddings, SMITEpro uses experimental mutation scores to realign a pretrained pLM’s per-site amino-acid likelihoods across the entire sequence. Evaluated on ESMC-300M [32], SMITEpro consistently improves performance across 106 diverse proteins from ProteinGym [33], achieving a 4.6-fold enrichment in top 1% hit rate over random selection. Ensembling SMITEpro with EVOLVEpro further increases top 1% hit-rate enrichment to 5.5-fold.

Applying this ensemble to a prospective engineering campaign of HpaB for L-DOPA production [34] yielded a 23.5% experimental hit rate for beneficial mutations. Post-hoc analysis with StabilityArc [35] revealed that most non-beneficial variants were predicted to be destabilizing, consistent with the stability-activity trade-off in which potentially activating mutations compromise a functional fold [36]. In hindsight, had we filtered our candidates using the StabilityArc scores, our hit rate would have been elevated to 40.0%. Together, these results establish a framework for active learning in protein engineering that pairs few-shot model alignment with stability prediction to maximize experimental hit rates.

## Results

Protein engineering campaigns must navigate a vast, largely unexplored sequence space using only a small number of experimentally measured variants (Figure 1A). Here, we present a novel method, called SMITEpro, which builds on top of a pretrained protein language model (pLM, we use ESMC-300M [32]) and prioritizes mutations for experimental testing. Rather than training a regression model on globally pooled sequence embeddings, SMITEpro masks each mutated position and fine-tunes the site-level amino-acid probability distribution using low-rank adaptation (LoRA) [37] (Figure 1B). Each candidate substitution is scored directly from the log-odds ratio between the mutant and wild-type amino acid probabilities at the masked site, much like how pLMs are used in zero-shot settings. During few-shot training, beneficial substitutions are pushed toward higher log-odds scores relative to the wild-type residue, while deleterious substitutions are penalized (Figure 1C). This formulation directs gradient updates toward the relative direction and magnitude of mutational effects, reshaping the pretrained evolutionary landscape without forcing the model to reproduce exact scalar assay readouts. At inference, the fine-tuned model scores unscreened variants to generate a ranked list of candidates for subsequent screening (Figure 1D).

**Fig. 1:**
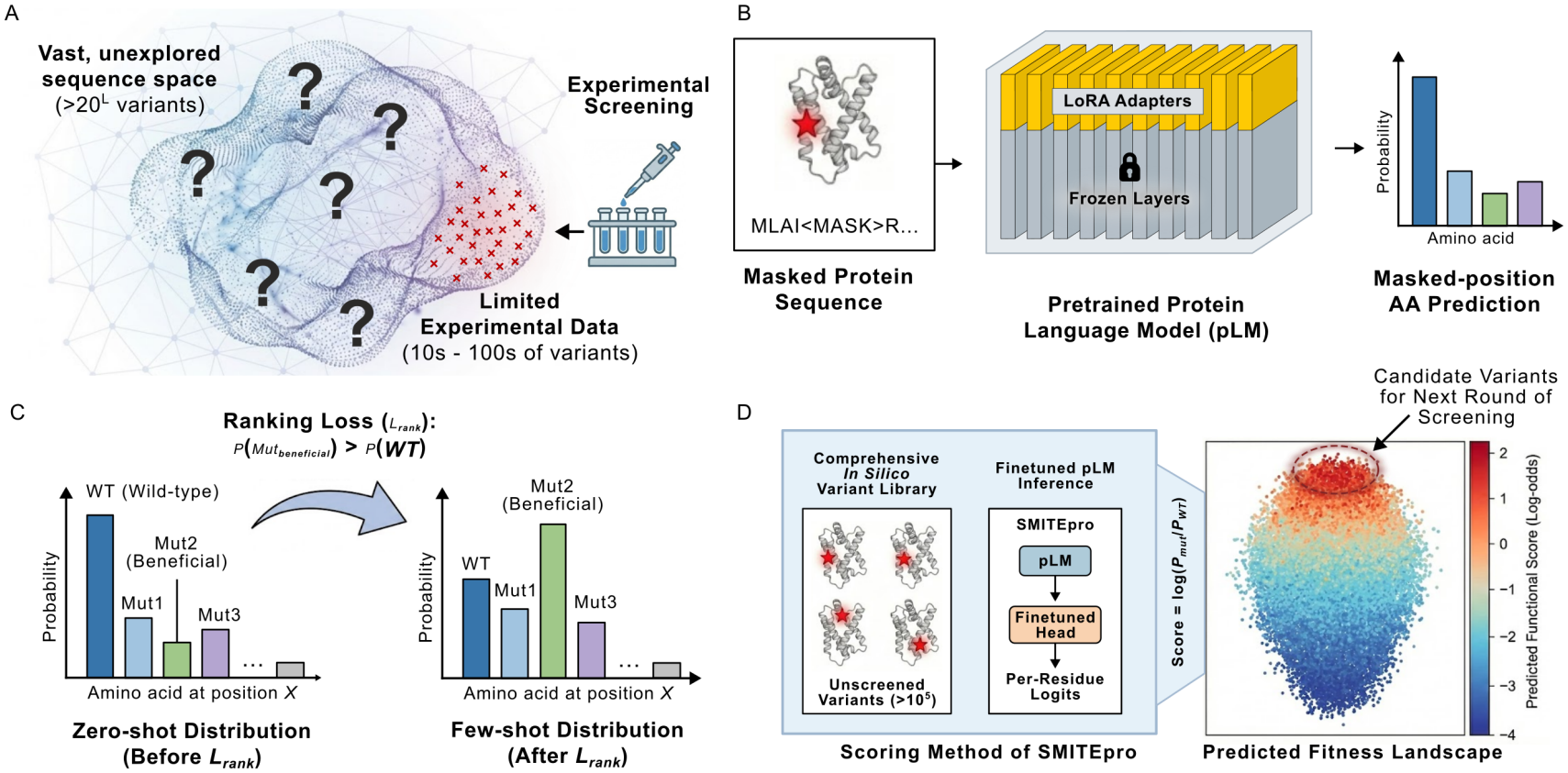
Overview of the SMITEpro framework for predicting protein fitness landscapes. (A) Limited experimental data covers a small fraction of the vast protein sequence space. (B) A pretrained protein language model processes sequences to output per-position amino acid probabilities, providing the initial zero-shot distributions. (C) The ranking loss (L_rank_) adjusts these zero-shot probabilities, shifting the few-shot distribution so known beneficial mutations rank higher than the wild-type. (D) The finetuned SMITEpro model computes log-odds scores for a comprehensive library of unscreened variants, generating a predicted fitness landscape to identify top candidates for future screening.

### Model development benchmark analysis

To establish an effective training objective for the low-*N* regime, we first evaluated candidate loss functions and regularization strategies across a 34-assay development benchmark [9] using ESMC-300M (Appendix 2, Table 1; Supplementary Data 1). Fine-tuning with standard cross-entropy loss rapidly overfit the small training sets, memorizing individual variants at the expense of generalization. Switching to a simple sign-based margin-ranking loss, which pushes beneficial (+1) and deleterious (−1) mutations apart in log-odds space, improved generalization. To further stabilize updates and preserve pretrained evolutionary priors, we tested explicit auxiliary penalties, including mean-squared-error (MSE) regression and Kullback–Leibler (KL) divergence against the frozen wild-type distribution. However, these competing objectives consistently hindered performance. Instead, pairing a smooth softplus margin-ranking loss with 15% contextual token dropout and site-level Shannon entropy regularization was found to be best at preventing overfitting, achieving the highest performance on 24 of the 34 assays.

We then expanded our analysis to 106 ProteinGym assays covering proteins with at least 100 mutated positions (Supplementary Data 1). On this larger benchmark, dense fine-tuning of the final two transformer blocks (23.12 million trainable parameters) yielded poor top 1% enrichment, with performance declining as the labeled mutation dataset was increased from 32 to 128 measurements. To address this limitation, we refined both the ranking objective and the adaptation architecture. First, for each variant *i* with measured effect *y_i_*, rather than setting its training weight *w_i_* uniformly (*w_i_* = 1) or linearly by effect magnitude (*w_i_* = |*y_i_*|), we weighted its ranking penalty and dynamic margin by its squared effect (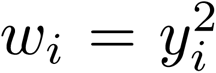). Second, we replaced dense two-block fine-tuning with low-rank adaptation (LoRA) across all attention blocks, reducing trainable parameters 12-fold to 1.91 million.

Evaluating these modifications across all 106 assays revealed a clear trade-off between global ranking and top-variant discovery (Appendix 2, Table 2). Weighting the ranking loss by the squared normalized target (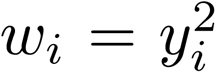) lowered Spearman’s *ρ* but substantially improved top 1% enrichment. This shift directly aligns with the goal of protein engineering, which prioritizes identifying the highest-performing variants rather than accurately ordering neutral or deleterious mutations. Pairing squared weighting with LoRA produced the strongest overall method, outperforming dense two-block fine-tuning across training sizes and reaching 4.60-fold top 1% enrichment at *K* = 128.

### Site-specific scoring extrapolates to unseen sequence positions while global pooling degrades with protein length

Global regression methods such as EVOLVEpro [27] average per-residue ESMC embeddings into a single vector per protein, diluting local mutational signals as sequence length increases. To test this effect, we compared the unseen-site ranking performance of SMITEpro and EVOLVEpro as a function of sequence length across 197 ProteinGym assays (Figure 2A). While EVOLVEpro remains competitive on short domains (*L <* 100), SMITEpro’s advantage scales strongly with protein length (*ρ* = 0.45, *p* = 4.1 × 10*^−^*^11^).

**Fig. 2:**
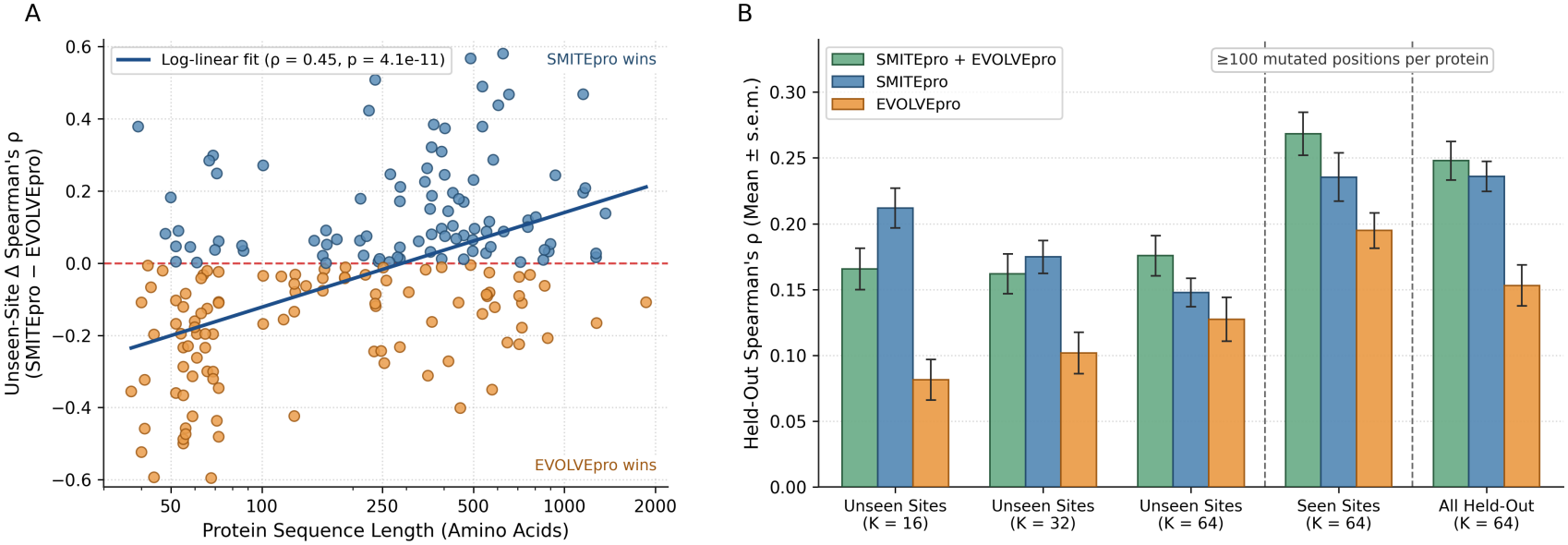
SMITEpro systematically outperforms EVOLVEpro at ranking mutations as protein length increases. (A) SMITEpro’s advantage at unseen sites scales with protein length. Difference in unseen-site Spearman’s rank correlation (ΔSpearman’s *ρ* = SMITEpro − EVOLVEpro at *K* = 32) plotted against protein sequence length *L* (log scale; *n* = 197 assays with unseen sites). The solid line shows the log-linear trend (*ρ* = 0.45, *p* = 4.1 × 10*^−^*^11^), and the red dashed line marks equal performance. (B) SMITEpro and its ensemble consistently outperform EVOLVEpro across longer proteins (≥ 100 mutated positions). Mean held-out Spearman’s rank correlation (*ρ* ± standard error) across the 106 benchmark assays partitioned into unseen sites (positions absent from the training set at training sizes *K* = 16, 32, and 64), seen sites (positions mutated in the training set at *K* = 64), and all held-out sites combined (*K* = 64) for the SMITEpro + EVOLVEpro ensemble, SMITEpro, and EVOLVEpro.

We then filtered down to the 106 ProteinGym assays containing ≥ 100 mutated positions to examine how SMITEpro compares to a global regression model when extrapolating to unexplored regions of the protein. For each assay, we partitioned held-out variants into *unseen sites* (positions absent from the training set) and *seen sites* (positions with at least one sampled substitution). Across both partitions and the combined pool, SMITEpro consistently outperformed EVOLVEpro, with an equal-weight ensemble achieving the highest overall accuracy (Figure 2B). SMITEpro’s advantage is most pronounced in the low-data regime because it adapts a pretrained prediction head rather than training a regression model from scratch (full scaling results in Appendix 2, Figure 1). At a training pool of 16 mutations, EVOLVEpro struggles to generalize to unseen sites (*ρ* = 0.08), whereas SMITEpro maintains strong ranking accuracy (*ρ* = 0.21, Wilcoxon signed-rank, *p* = 7.6 × 10*^−^*^10^). As training data increases to 64 mutations, SMITEpro continues to lead on both seen sites (*ρ* = 0.24 vs. 0.19) and all held-out variants combined (*ρ* = 0.24 vs. 0.15). Combining both models in an equal-weight ensemble pushes overall performance even further (*ρ* = 0.25; Figure 2B).

### SMITEpro and its ensemble improve recovery of highly functional variants

Due to cost and time expense, protein engineering campaigns are often limited to evaluating a relatively small number of top-ranked variants [7, 8]. What matters most is whether those few selected variants improve function. To better evaluate our model in this context, we looked at top-*N* variant discovery in two ways: across training set sizes at a fixed screening budget of *N* = 20 (Figures 3A, C), and across screening budgets from *N* = 10 to 40 averaged over all training sizes (Figures 3B, D).

**Fig. 3:**
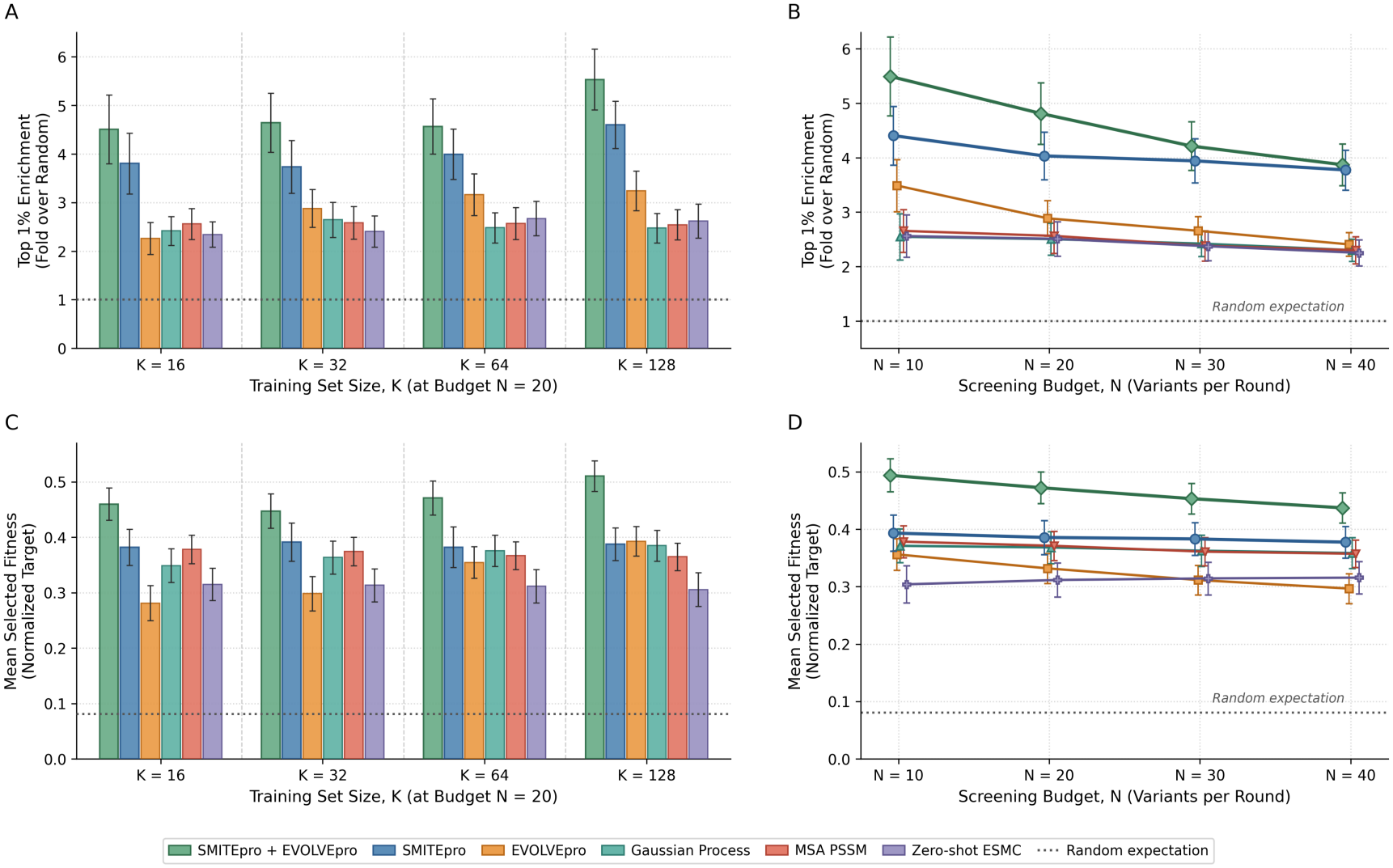
SMITEpro and the SMITEpro + EVOLVEpro ensemble outperform baselines in top-*N* variant discovery. (A) Top 1% enrichment factor at the *N* = 20 screening budget across training set sizes 16, 32, 64, and 128. (B) Top 1% enrichment factor across screening budgets 10, 20, 30, and 40, averaged across training sizes *K* within each assay. (C) Mean selected normalized fitness at *N* = 20 across training set sizes 16, 32, 64, and 128. (D) Mean selected normalized fitness across screening budgets 10, 20, 30, and 40, averaged across training sizes *K*. Horizontal dotted lines mark the random expectation of 1.0× enrichment in panels A and B and mean pool fitness 0.081 in panels C and D. Error bars are standard error of the mean throughout.

At a set screening budget of *N* = 20, standalone SMITEpro outperformed all individual baselines in top 1% enrichment across every training size, achieving 3.80-fold enrichment at *K* = 16 (vs. 2.26-fold for EVOLVEpro) and rising to 4.60-fold at *K* = 128 (vs. 3.24-fold for EVOLVEpro; Figure 3A). It also maintained higher mean selected fitness even at the smallest training size, reaching 0.38 at *K* = 16 compared to 0.28 for EVOLVEpro (Figure 3C).

We also evaluated an ensemble approach where we min–max scaled SMITEpro and EVOLVEpro predictions onto [0, 1] and averaged them with equal weight. This ensemble outperformed all individual baselines, including standalone SMITEpro, EVOLVEpro, Gaussian process regression, MSA PSSM, and zero-shot ESMC, across every training size and screening budget (Figure 3). At *N* = 20, the ensemble increased top 1% enrichment from 4.51-fold at *K* = 16 to 5.53-fold at *K* = 128 (Figure 3A), while mean selected fitness rose from 0.46 to 0.51 (Figure 3C). This lead held across all tested screening budgets from *N* = 10 to 40 (Figure 3B, D), motivating our decision to deploy the ensemble for prospective enzyme engineering.

### Engineering HpaB for L-DOPA production

To experimentally validate our method, we deployed the SMITEpro + EVOLVEpro ensemble to engineer HpaB, the catalytic subunit of the *Escherichia coli* 4-hydroxyphenylacetate 3-monooxygenase (HpaBC) system, for enhanced biosynthesis of L-DOPA [38]. We trained the ensemble using curated measurements from two prior HpaB mutational datasets [34, 39] (Supplementary Data 2), both measured with an L-DOPA-responsive GFP biosensor in which cellular fluorescence reports L-DOPA production. To test whether the ensemble could drive gains across different stages of an evolutionary trajectory, we scored all untested single substitutions on six progressively mutated HpaB backgrounds (Supplementary Data 3), ranging from wild-type to an already highly active quintuple mutant (28.78× wild-type activity). We excluded all mutations used in training from the candidate pool available for the model to select from, so that each evaluation was a novel mutation, then selected the top 20 candidates per background (120 total). Of these, 119 were successfully cloned and assayed in plate-matched biological triplicates (Figure 4; Supplementary Data 2).

**Fig. 4:**
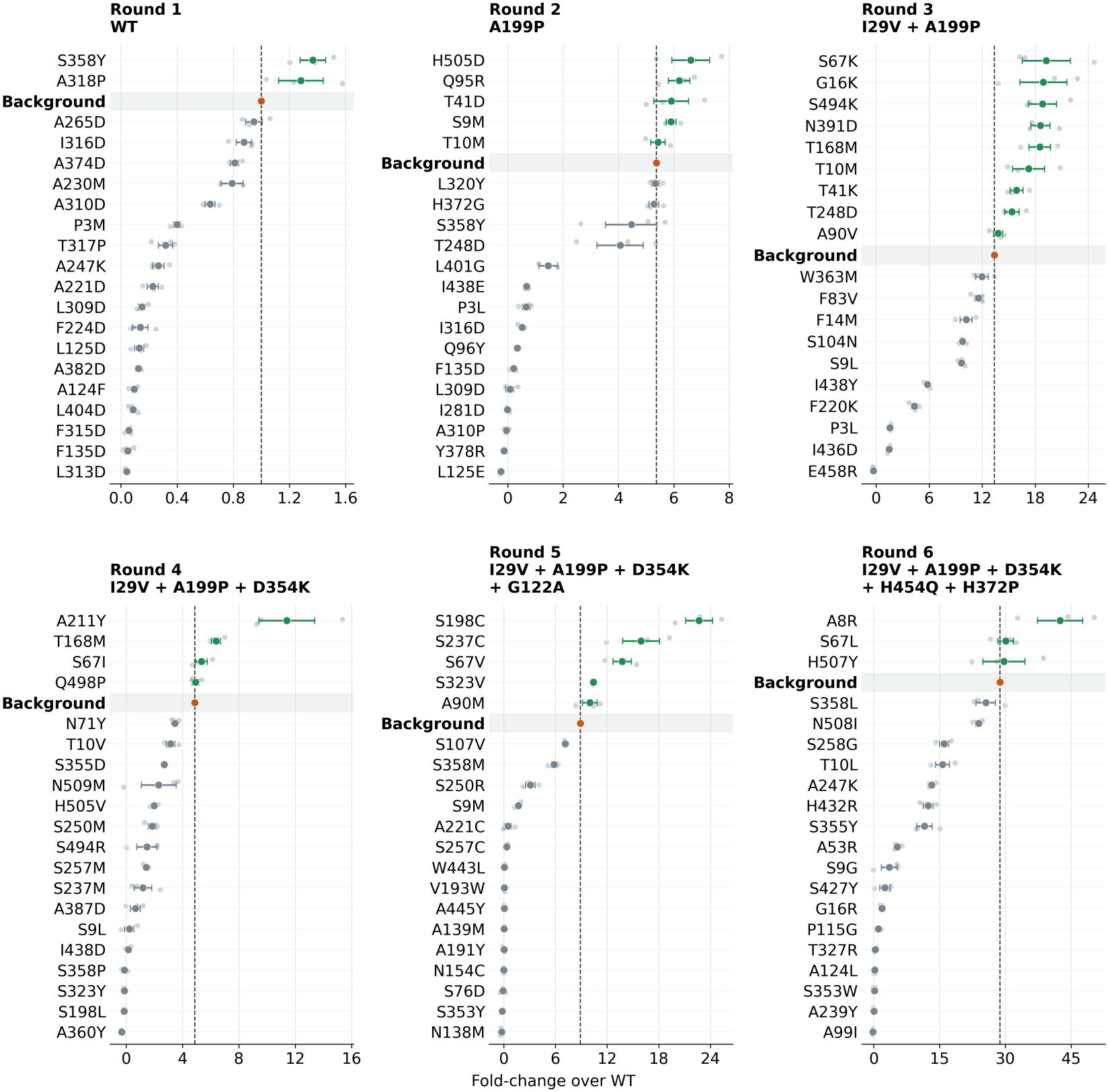
The SMITEpro + EVOLVEpro ensemble discovers novel activity-enhancing HpaB mutations across six backgrounds. Each panel displays the 20 top-ranked single-amino-acid substitutions (19 in Round 3) selected by the ensemble on the indicated parental background, plotted on independently scaled linear WT-relative axes. Gray dots show individual plate-matched biological replicate measurements; colored circles and horizontal bars show the arithmetic mean (*n* = 3 single-plate replicates for 112 of 119 candidates). Orange circles and vertical dashed lines mark each round’s parental background control at its calibrated WT-relative activity; green circles denote variants whose mean activity exceeded the matched parental background, and gray circles denote variants at or below the parental background. Across all six rounds, the ensemble achieved a 23.5% hit rate, with the top Round 6 mutant reaching a 42.5-fold improvement in L-DOPA production over wild-type.

Across all six backgrounds, 28 candidates (23.5%) improved upon their respective parental template, and 67 (56.3%) outperformed wild-type HpaB. Hit rates were substantially higher on the five evolved templates than on wild-type, where only two variants exceeded the baseline. This lower wild-type hit rate is expected, as excluding 329 previously measured wild-type single mutants removed many of the strongest beneficial mutations already present in the training data (Appendix 2, Figure 2). Among the evolved backgrounds, the double-mutant template yielded the highest hit rate, with 9 of 19 candidates (47.4%) surpassing the parent, led by S67K at 19.25× wild-type activity. The ensemble continued to find substantial gains on higher-order templates: A211Y delivered a 2.34-fold jump over the triple-mutant parent, and S198C reached 22.68× wild-type activity on the quadruple-mutant background. Even on the highest-activity quintuple-mutant background, three candidates outperformed the parent, with the top sextuple variant (A8R) achieving a 42.49-fold improvement in L-DOPA signal over wild-type HpaB.

### Post-hoc stability predictions help interpret the experimental outcomes

Although the ensemble method identified beneficial variants on every template, the proportion of candidates that lost activity relative to their parent rose sharply on the most heavily mutated backgrounds, reaching 15 of 20 on the quadruple mutant (Round 5) and 17 of 20 on the quintuple mutant (Round 6). Because activity-enhancing mutations often erode fold stability as they accumulate, and our ensemble was trained solely on functional readouts and not on thermodynamic stability, we hypothesized that stability depletion drove this drop in hit rate. To test this hypothesis, we used StabilityArc [35], a pLM-based stability predictor, to retrospectively score all 119 assayed variants on their respective HpaB backgrounds (Figure 5).

**Fig. 5:**
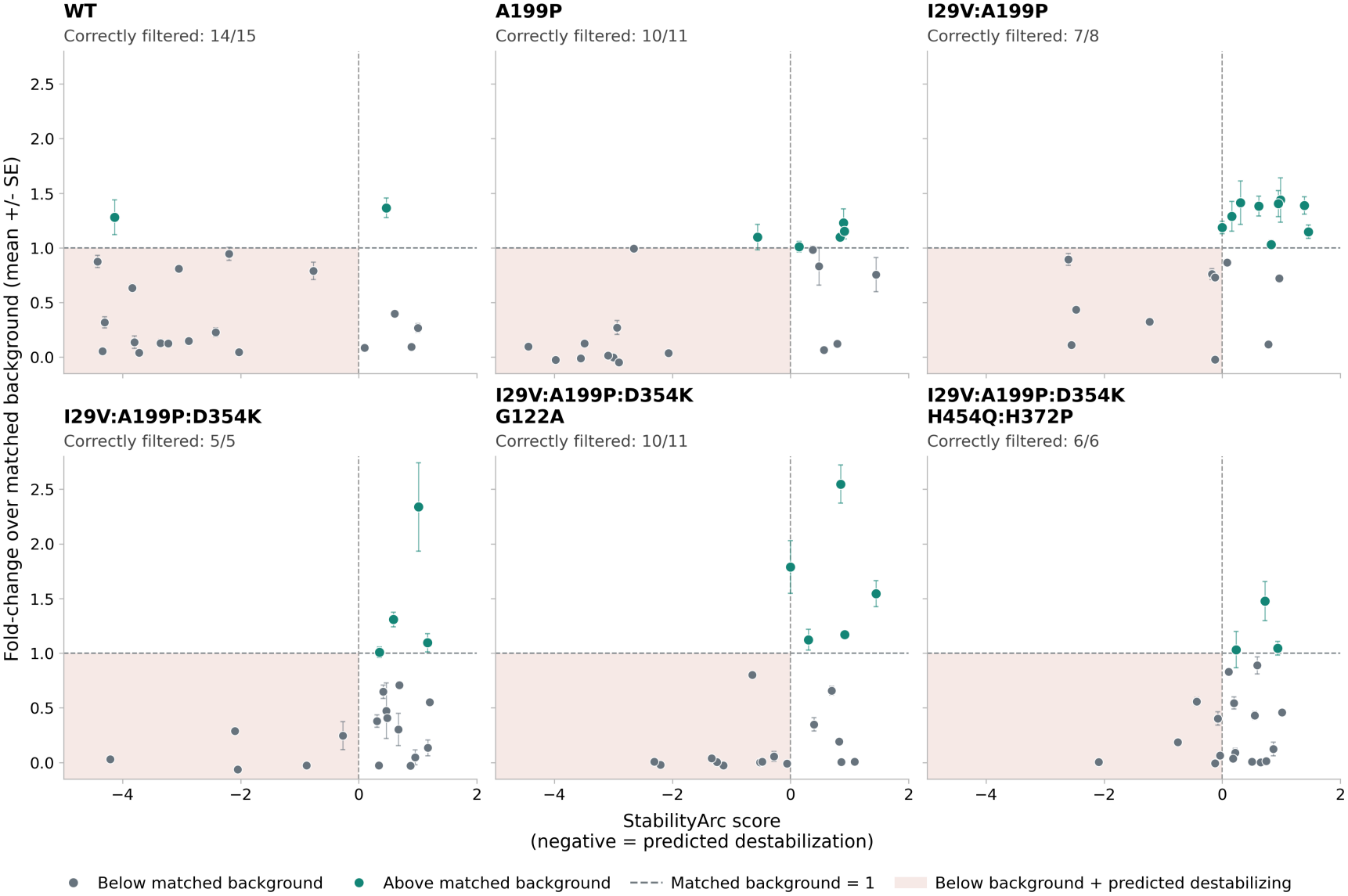
Post-hoc StabilityArc predictions flag most non-beneficial HpaB mutations as structurally destabilizing. Each point represents one tested single substitution (*n* = 119 total across six backgrounds), scored by StabilityArc on its corresponding experimental background. Vertical error bars indicate mean ± standard error from biological replicates relative to the parental background. Gray circles indicate variants measured below the background; teal circles indicate variants exceeding the background. Horizontal dashed lines mark the parental background (fold-change = 1.0), and vertical dashed lines mark a neutral StabilityArc score (where negative values indicate predicted destabilization). The shaded pink quadrant highlights variants that were both predicted destabilizing and measured below their parental background. Each panel reports the fraction of predicted destabilizing variants that fell below the matched parental background.

The StabilityArc predictions strongly supported our hypothesis. Across the entire campaign, 52 of the 91 variants that fell below their parental control were predicted to be destabilizing (StabilityArc score *<* 0), compared to only 4 of the 28 improved variants. This separation was even more pronounced on the five evolved templates (Rounds 2 through 6), where 38 of 41 predicted destabilizing substitutions (92.7%) failed to improve upon their parent, and two of the three exceptions had nearly neutral scores (T41K in Round 3 at −0.004; S237C in Round 5 at −0.003). If we had filtered our experimentally tested variants by retaining all candidates predicted by StabilityArc to be stabilizing or neutral (≥ −0.01 StabilityArc score), we would have shifted the hit rate of improved variants from 23.5% to 40.0%, dropping 2 mutants with improved function and 52 mutations that decrease function, yielding a recall rate of 92.9%. Together, these findings indicate that fold destabilization accounts for many of the observed failures, suggesting that pairing the SMITEpro + EVOLVEpro ensemble with an explicit stability filter could further improve hit rates in multi-round engineering campaigns.

## Discussion

Using machine learning methods for protein engineering with limited experimental data forces a trade-off between the broad generalization of zero-shot models and the risk of overfitting with task-specific supervised methods. SMITEpro bridges this gap by adapting a pretrained protein language model’s (pLM) residue-level predictions directly to experimental measurements. Rather than training a separate predictor from scratch, SMITEpro uses a ranking objective to steer existing masked-marginal predictions toward the target function. Our benchmark comparisons and prospective campaign demonstrate that this approach is effective even with small training sets.

The performance differences between SMITEpro and EVOLVEpro [27] highlight how each representation handles local single-residue substitutions and protein length. EVOLVEpro relies on dense pretrained embeddings, but by mean-pooling token representations across the full sequence length it dilutes the signal of any single amino acid change. As protein length increases, this site-specific signal weakens and regressors trained on globally pooled embeddings lose resolution. SMITEpro bypasses global pooling when scoring mutations while still using the surrounding sequence as context. Because LoRA modifies attention projections shared across all tokens, supervising the masked-marginal distribution at a handful of training sites shifts predicted amino acid preferences at unseen positions. Consequently, SMITEpro’s relative advantage over pooled-embedding baselines grows with protein length. Pairing SMITEpro with EVOLVEpro provides both high-resolution amino acid information and evaluation on a whole-protein basis. Experimental measurements of L-DOPA production in our prospective HpaB campaign confirm that this ensemble prioritizes high-activity variants across multi-round trajectories.

Evaluating models for directed evolution also requires metrics that match experimental goals. Many existing protein fitness benchmarks assess global rank correlation (Spearman *ρ*) across all measured mutations [33, 40]. However, global correlation treats errors among deleterious and neutral variants equally with errors among beneficial ones. This treatment can obscure which methods best identify novel, high-performing candidates [25]. Our squared-target ranking objective reflects this distinction, trading lower global *ρ* for sharper resolution in the top 1% where beneficial mutations reside (Table 1). This trade-off does not make regression approaches such as EVOLVEpro unnecessary, as our ensemble results show that regression adds value. Instead, ranking-based adaptation provides a complementary strategy to maximize the utility of a small initial screen when guiding subsequent rounds of experiments.

Beyond EVOLVEpro, several other supervised and semi-supervised frameworks have been developed for low-*N* fitness prediction, including machine learning-assisted directed evolution (MLDE) [41], composite-kernel Gaussian processes such as Kermut [42], non-parametric transformers such as ProteinNPT [43], and contrastive language model fine-tuning via ConFit [44]. Each carries distinct trade-offs in the low-*N*, whole-protein regime. Classical MLDE regressors excel within focused combinatorial libraries over a few fixed sites, but cannot generalize to unmutated positions without informative sequence priors. Kermut provides uncertainty estimates by combining mean-pooled ESM-2 embeddings with a local structural kernel, yet when using a sequence-only formulation on low-*N* datasets, it performs poorly. ProteinNPT avoids global pooling via axial attention, but depends on MSA inputs and larger training sets. ConFit is conceptually closest to SMITEpro, using LoRA to adapt pLM log-likelihood ratios via ranking, but its unweighted pairwise loss with KL regularization was attempted here and tends to favor global rank order over top-variant discovery. Multiple sequence alignment (MSA)-based models, including GEMME [45], EVE [46], MSA Transformer [47], and TranceptEVE [15], offer another strong source of evolutionary signal and can outperform single-sequence language models when deep, diverse alignments are available. However, their performance degrades on orphan proteins, de novo designs, or heavily engineered scaffolds where homologous sequences are sparse, whereas single-sequence adaptation with SMITEpro requires no alignment construction.

A practical advantage of SMITEpro is its low computational cost and flexibility. Applying LoRA across all attention blocks limits training to *<*1% full model parameters, which mitigates overfitting in the low-*N* regime and keeps training lightweight. Fine-tuning on a typical low-*N* dataset runs in minutes on a single A100 GPU, making it straightforward to iteratively retrain between experimental rounds. In multi-round campaigns, SMITEpro naturally supports mutation stacking; as beneficial mutations are fixed into the background, the model incorporates cumulative measurements from all prior rounds and updates its predictions for the new parent sequence. Finally, because the framework relies only on masked-marginal predictions, it can be applied directly to any masked pLM as newer architectures emerge and provide better baseline performance.

For practical engineering campaigns, we recommend a two-stage workflow. When no initial experimental measurements exist, campaigns can be initialized using zero-shot predictions from a protein language model, structure-based design, or a small, positionally diverse panel of single mutants to seed the first round [12, 18, 41]. Once an initial set of measurements is available, we recommend combining the SMITEpro and EVOLVEpro ensemble with a post-hoc stability filter. Activity-focused models can occasionally propose destabilizing mutations that fail to express or fold, and filtering candidates by predicted ΔΔ*G* substantially improves experimental hit rates. In our HpaB campaign, post-hoc filtering with StabilityArc [35] increased hit rate from 23.5% to 40.0%. Practitioners can readily substitute their preferred stability predictor in this step, such as Stability Oracle [48], FoldX [49], or ThermoMPNN [50].

Our study has two primary limitations. First, SMITEpro is designed for regimes where experimental evaluation is slow or expensive. When large labeled datasets are already available or high-throughput assays make screening thousands of variants inexpensive, standard supervised models or fuller fine-tuning can learn the fitness landscape directly without relying as heavily on zero-shot priors. Second, the majority of our comparative benchmarking is retrospective across ProteinGym datasets. Ideally, SMITEpro would be evaluated head-to-head against EVOLVEpro and other baselines in prospective, multi-round campaigns across multiple distinct protein families. Because prospective wet-lab validation is resource-intensive, we restricted prospective testing here to a single enzyme (HpaB). Broader prospective validation across diverse protein folds and functions will be an important test of how widely these low-*N* gains generalize.

## Methods

### Computational analyses and benchmarking

We used single-substitution assays from ProteinGym [33]. Training sets contained 16, 32, 64, or 128 variants, with the same saved training and held-out variants used for each method. Zero-shot scores were evaluated on the corresponding held-out pool rather than on a separate set of variants. The complete comparison contained 106 assays with at least 100 distinct mutated positions and results at every training size and selection budget (Supplementary Data 1).

Top 1% precision was defined as the fraction of the top-*N* predictions at or above the held-out pool’s 99th-percentile fitness threshold, including ties. Fold enrichment was defined as the ratio of this fraction and the fraction of qualifying variants in that pool. Mean selected fitness was the average normalized target value among the top-*N* predictions. Replicate results were averaged within each assay before averaging across assays. Any ties at the top-1% cutoff were resolved by averaging across the tied variants.

Additional comparisons used EVOLVEpro [27] (a random forest regressor trained on mean-pooled ESMC embeddings), sequence-kernel Gaussian process regression with a fixed zero-shot prior based on Kermut [42], an alignment-based position-specific scoring model [51], zero-shot ESMC [32], and random selection. One-hot machine-learning-guided directed evolution (MLDE) [5] was not included in the whole-protein single-mutant benchmark because one-hot models assign a constant baseline prediction to all unseen sequence positions outside the initial training sites, and therefore cannot explore beyond previously mutated sites.

#### Zero-Shot Mutation Prediction

To establish a baseline for functional prediction, we employed the pretrained ESMC-300M model [32] in zero-shot inference mode. Individual amino acid positions were masked in the input sequence, and the model predicted a probability distribution over amino acids at each masked position.

For each position, we computed the *log-odds* between the probability of the mutant amino acid (mut) and the wild-type (WT) residue:

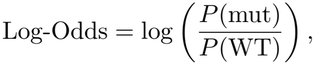

where *P* (mut) is the predicted probability of the mutant residue and *P* (WT) is the predicted probability of the wild-type residue at the same position.

#### Few-Shot Learning Approach

To adapt ESMC-300M for functional prediction in the low-*N* regime, we used low-rank adaptation (LoRA) [37] with rank *r* = 8, scaling factor *α*_LoRA_ = 16, and LoRA dropout of 0.1 applied to the attention query–key–value projection layers, while keeping the final sequence prediction head unfrozen and all remaining backbone weights frozen. This parameter-efficient configuration limits the number of trainable parameters fit to a small experimental training set.

Prior to training, continuous experimental DMS scores were mapped onto [−1, 1] using midpoint normalization anchored by the minimum score, maximum score, and wild-type measurement (set to zero). Here, beneficial mutations map to positive values and deleterious mutations map to negative values. For each training set size *K* ∈ {16, 32, 64, 128}, the initial training library was constructed deterministically by ranking all single substitutions based on a weighted combination of their zero-shot ESMC score and site-level entropy. Top-scoring substitutions at distinct sequence positions were greedily selected in successive passes until *K* variants were obtained. All compared methods were trained on the exact same *K*-variant set and evaluated on the identical held-out variant pool.

For each training variant *i* carrying substitution(s) at site(s) *M_i_*, we generated a masked input sequence *x̃_i_* by replacing all positions *k* ∈ *M_i_* with the mask token. Extending the single-site log-odds score defined above, we computed the variant’s summed site-level log-odds score Δ*_i_* from the masked marginal distribution over the 20 standard amino acids:

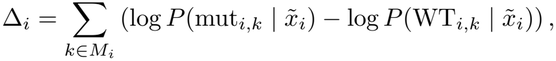

where mut*_i,k_* and WT*_i,k_* denote the mutant and wild-type residues at position *k*, respectively.

The model was trained with a squared-target dynamic-margin ranking objective and site-level Shannon entropy regularization:

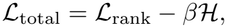

where the loss L_rank_ represents the dynamic-margin ranking objective, and the term *β*H implements the entropy regularization. Both terms are defined below.

For non-neutral training variants (*y_i_* ≠ 0), let 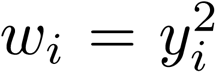 denote the squared target weight and *m_i_* = *m* + *w_i_* denote the dynamic margin with base margin *m* = 0.1. The ranking loss over a minibatch *B* is given by a smooth softplus margin penalty:

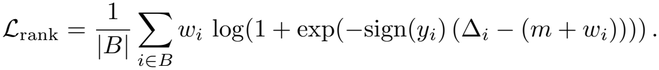

Neutral targets (*y_i_*= 0) receive zero weight (*w_i_*= 0) and do not contribute to L_rank_.

For entropy regularization, we use

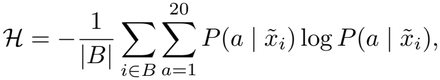

the mean Shannon entropy of the predicted amino acid distribution at the masked target position, weighted by *β* = 0.1. Subtracting *β*H from the dynamic-margin loss penalizes overconfident collapse of the site-level distribution during few-shot finetuning.

To further prevent memorization of the wild-type sequence context during training, we applied contextual token dropout [31, 52, 53], randomly masking non-pad, non-target context residues with probability *p* = 0.15 in each training step while keeping inference deterministic on the unmasked context sequence. Models were optimized for a fixed budget of 200 gradient steps using AdamW (initial learning rate 1 × 10*^−^*^3^, weight decay 0.05) with a cosine annealing learning-rate schedule decaying to *η*_min_ = 1 × 10*^−^*^5^ and a dynamic minibatch size of max(4, min(⌊*K/*2⌋, 16)). Benchmark runs were repeated across three random seeds ({42, 123, 456}), and replicate metrics were averaged within each assay prior to cross-assay aggregation.

A key distinction between SMITEpro and regression-based methods such as EVOLVEpro is where the mutation score is calculated. EVOLVEpro uses a pooled sequence representation as input to a scalar predictor. SMITEpro instead calculates its score from amino acid probabilities at the mutated position, using the surrounding sequence as context. This avoids pooling the final mutation score across the entire sequence, though it does not imply that prediction sensitivity is independent of protein length.

### Experimental Validation

#### Prospective HpaB model training and candidate selection

To generate prospective predictions for HpaB, we trained three pooled SMITEpro + EVOLVEpro ensembles across random seeds (101, 202, and 303), with each ensemble shared across all six parental backgrounds. Starting from two prior HpaB mutational datasets [34, 39], the curated training table contained 387 rows: 330 retained experimental measurements (328 single-site and 2 multi-site) and 57 background-specific residual rows (42 single-step and 15 multi-step), totaling 370 single-site and 17 multi-site entries relative to their respective parental backgrounds. Residual targets were computed by subtracting parent activity from child activity. Signed activity targets were normalized by dividing by the 95th percentile of their absolute values (13.88) and clipping to [−1, 1], with EVOLVEpro subsequently min–max scaling targets onto [0, 1]. During SMITEpro training, all mutated positions in a multi-mutant were masked simultaneously and their site-level log-odds were summed. SMITEpro used the same LoRA architecture and squared-target ranking objective as the ProteinGym benchmark, trained for 50 gradient steps with a batch size of 16, while EVOLVEpro used a 100-tree random forest on mean-pooled embeddings from the frozen base ESMC-300M model. For each background and seed, we scored all untested single-amino-acid substitutions (Supplementary Data 3), excluded any full sequence present in the training table, min–max scaled predictions from each model onto [0, 1], and averaged them with equal weight. After retaining the highest-scoring substitution at each position, we took each seed’s top 100 candidates, required appearance in at least two of the three seed lists, and selected the top 20 candidates per background by mean rank (120 total).

#### HpaB cloning, L-DOPA biosensor assay, and plate normalization

Prospective experimental evolution of the two-component *E. coli* 4-hydroxyphenylacetate 3-monooxygenase (HpaBC) complex was performed using a dual-plasmid expression and L-DOPA biosensor system in *E. coli* DH10B (New England Biolabs) as described in Gutierrez et al. [34]. Briefly, the expression plasmid constitutively expressed the flavin reductase subunit HpaC and placed the monooxygenase subunit HpaB (derived from PDB: 6EB0; wild-type amino acid and nucleotide sequences in Supplementary Data 2) under anhydrotetracycline (aTc)-inducible P_LtetO-1_ control; the reporter plasmid encoded an L-DOPA-responsive DopA transcription factor driving GFP expression. Site-directed single-amino-acid substitutions predicted by the SMITEpro + EVOLVEpro ensemble on each round’s parental HpaB background were assembled as synthetic DNA fragments (Twist Bioscience) via Golden Gate cloning with BsaI-HFv2 (New England Biolabs) and transformed into chemically competent DH10B DopA-reporter cells (Mix & Go Transformation Buffer Set, Zymo Research).

For each construct and plate-matched parental background control, three independent colonies were inoculated into 1 mL LB medium (Lennox formulation) supplemented with 100 *µ*g mL*^−^*^1^ carbenicillin and 34 *µ*g mL*^−^*^1^ chloramphenicol in 96-well deep-well plates and grown overnight (16 h, 37 *^◦^*C, 950 rpm). Overnight cultures were diluted 1:50 into fresh selective LB medium containing 0.5 mg mL*^−^*^1^ L-ascorbic acid, grown for 2 h at 37 *^◦^*C (950 rpm), and split into paired induced (20 nM aTc; 10 nM aTc for high-activity late-stage backgrounds to prevent biosensor saturation) and uninduced cultures. After 4 h of induction at 37 *^◦^*C, culture aliquots were transferred to black, clear-bottom 96-well microplates (Corning 3631), and optical density at 600 nm (OD_600_) and GFP fluorescence (485 nm excitation, 535 nm emission) were measured on a Tecan Infinite M Plex plate reader.

For each biological replicate, specific fluorescence (RFU*/*OD_600_) was background-corrected by subtracting the paired uninduced culture reading and divided by the mean specific fluorescence of the parental background control wells on the same plate. When assaying candidate variants, we aimed to evaluate an intact triplicate of three independent colonies. We achieved this *n* = 3 replication for 112 of the 119 tested candidates; for the remaining seven candidates, transformation failures limited our evaluation to one or two colonies.

To standardize activities relative to wild-type HpaB across all evolutionary rounds, we multiplied the plate-normalized fold-changes by a calibrated baseline activity factor specific to each parental background. These background-to-WT multipliers ranged from 1.00 for the initial wild-type to 28.78 for the quintuple mutant.

#### Post-hoc StabilityArc scoring

To evaluate predicted thermodynamic stability changes (ΔΔ*G*) for the 119 experimentally characterized HpaB variants, we scored all single-amino-acid substitutions relative to the matched parental background sequence using StabilityArc [35] (Supplementary Data 2). A negative stability score (score *<* 0, corresponding to predicted ΔΔ*G >* 0) indicates predicted destabilization relative to the parental background, whereas a positive score indicates predicted stabilization. Within each round, we evaluated the fraction of predicted destabilizing variants (score *<* 0) that experimentally fell below the matched parental background (fold-change *<* 1.0).

## Declarations

### Data availability

The ProteinGym DMS benchmark datasets are publicly available at https://proteingym.org. All processed benchmark evaluation tables, HpaB wild-type sequences, prior training data, plate-level biosensor measurements, full HpaB mutational predictions, and post-hoc StabilityArc scores generated in this study are provided in Supplementary Data 1–3 and in the GitHub repository.

### Code availability

The SMITEpro training, evaluation, baseline comparison, and figure generation pipelines are available at https://github.com/AaronFeller/SMITEpro.

## Supplemental Information

- Appendix A is provided at the end of this document.
- **Supplementary Data 1:** Metadata and literature references for the 106 ProteinGym benchmark assays and 34 development assays, together with source data for Figs. 2 and 3.
- **Supplementary Data 2:** Wild-type reference sequences, SMITEpro prior training dataset (375 variants), and variant- and replicate-level experimental fluorescence readouts across six engineering rounds.
- **Supplementary Data 3:** Predictions for all mutations across six backgrounds in HpaB.

### Author contributions

A.L.F. conceived the study, developed the SMITEpro framework and computational benchmark pipelines, analyzed the data, and wrote the manuscript. I.M.H. performed the HpaB cloning and L-DOPA biosensor experiments. D.G. contributed to the engineering campaign design and experimental platform. P.R.W. contributed to the conceptual design of the computational pipeline. E.F performed cloning. A.D.E. and C.O.W. supervised the research and revised the manuscript.

## Acknowledgments

Computational analyses were performed using the Biomedical Research Computing Facility at UT Austin, Center for Biomedical Research Support. RRID#: SCR_021979.

## Supplementary Information

### Composite Loss Function and Regularization Ablations

During the development of SMITEpro, prior to adopting LoRA and squared-target weighting in the final pipeline, we investigated a four-term composite training objective on ESMC-300M by unfreezing the final two transformer blocks and sequence head. This approach isolated the effects of 15% contextual token dropout and the four loss terms: (i) a site-level margin-ranking loss (L_rank_, weighted by *δ*), (ii) a scalar mean-squared-error regression penalty between predicted log-odds and normalized fitness (L_MSE_, weighted by *γ*), (iii) a Kullback–Leibler divergence penalty constraining non-mutated context positions toward the frozen zero-shot ESMC distribution (L_KL_, weighted by *α*), and (iv) site-level Shannon entropy regularization (H, weighted by −*β*). Table 1 summarizes the number of assays (out of 34 development assays evaluated across *K*-shot rounds) in which each configuration achieved the top mean fitness among compared methods. Of these 34 developmental assays, 21 overlapped with the 106-assay ProteinGym evaluation benchmark.

**Table 1:** Ablation of composite loss terms and contextual token dropout across 34 development assays.

| Objective / Regularization Configuration | Active Terms | Top Assays<br>(of 34) |
|---|---|---|
| **SMITEpro (Ranking + Entropy + 15% Dropout)** | ℒ<sub>rank</sub> − *β*ℋ | **24** |
| Full four-term composite objective | *α*ℒ<sub>KL</sub> − *β*ℋ + *γ*ℒ<sub>MSE</sub> + *δ*ℒ<sub>rank</sub> | 22 |
| Entropy + MSE + Ranking (no KL) | −*β*ℋ + *γ*ℒ<sub>MSE</sub> + *δ*ℒ<sub>rank</sub> | 22 |
| KL + MSE + Ranking (no Entropy) | *α*ℒ<sub>KL</sub> + *γ*ℒ<sub>MSE</sub> + *δ*ℒ<sub>rank</sub> | 22 |
| Ranking only (with 15% Dropout) | *δ*ℒ<sub>rank</sub> | 22 |
| Ranking + Entropy (no Dropout) | ℒ<sub>rank</sub> − *β*ℋ (no mask) | 22 |
| KL + Entropy + MSE (no Ranking) | *α*ℒ<sub>KL</sub> − *β*ℋ + *γ*ℒ<sub>MSE</sub> | 21 |
| KL + Ranking only | *α*ℒ<sub>KL</sub> + *δ*ℒ<sub>rank</sub> | 21 |
| Unregularized Ranking (no Entropy/KL/-Dropout) | ℒ<sub>rank</sub> (unregularized) | 19 |
| EVOLVEpro baseline | RF on pooled embeddings | 8 |

To transition from the development loss ablation to the full ProteinGym benchmark, we evaluated two architectural and objective refinements across all 106 assays (Table 2): (i) weighting each variant’s ranking penalty and dynamic margin by target magnitude (*w_i_* = |*y_i_*| or 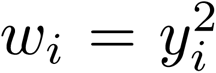) rather than uniform binary signs (*w_i_*= 1), and (ii) replacing dense unfreezing of the final two transformer blocks (23.12M trainable parameters; 6.94% of ESMC-300M) with parameter-efficient LoRA adapters across all attention blocks (1.91M trainable parameters including the sequence head; 0.57%, a 12.1-fold parameter reduction).

Comparing global rank correlation against top-tail discovery highlights a clear trade-off between ordering the full mutational space and recovering extreme beneficial variants. Uniform binary weighting (*w_i_* = 1) with dense two-block unfreezing preserved the highest full-pool Spearman’s *ρ* (0.406 at *K* = 128), largely by maintaining the pretrained zero-shot separation across neutral and deleterious variants, yet yielded low top 1% enrichment (2.54-fold). Increasing focus on extreme targets through magnitude weighting (*w_i_* = |*y_i_*|) improved low-*K* enrichment (3.41-fold at *K* = 32), but dense two-block updates overfit as the training set expanded to *K* = 128 (3.19-fold). Decoupling backbone adaptation from target weighting shows that both components are required: LoRA alone with uniform weighting (*w_i_* = 1) yielded the lowest enrichment (1.56-fold at *K* = 128), whereas squared-target weighting (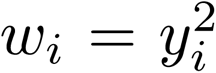) resolved high-*K* overfitting even for dense two-block unfreezing (4.36-fold standalone; 5.18-fold ensembled). Pairing LoRA with squared-target weighting (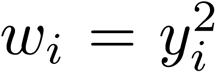) delivered the best overall performance with 12.1-fold fewer trainable parameters, achieving 4.60-fold standalone enrichment, 5.53-fold ensemble enrichment, and higher full-pool Spearman’s *ρ* than dense two-block unfreezing (0.266 vs. 0.235 at *K* = 128).

**Table 2:** Comparison of backbone adaptation strategy and target weighting on the 106 ProteinGym discovery-benchmark assays with matched held-out predictions for all configurations and training sizes (*K* = 32, 64, 128). Spearman’s *ρ* is calculated over the full held-out variant pool; top 1% enrichment is calculated among the *N* = 20 top-ranked variants relative to the top 1% hit rate in that pool. Both metrics are reported as mean ± standard error across the same 106 assays.

| Adaptation strategy | Trainable params (%) | Rank weight | *K* = 32 | *K* = 64 | *K* = 128 |
|---|---|---|---|---|---|
| **A. Held-out Spearman's** *ρ* |  |  |  |  |  |
| Last 2 blocks | 23.12M (6.94%) | *w<sub>i</sub>* = *y<sub>i</sub>*<sup>2</sup> | 0.157 ± 0.010 | 0.190 ± 0.011 | 0.235 ± 0.013 |
| Last 2 blocks + EVOLVEpro | 23.12M (6.94%) | *w<sub>i</sub>* = *y<sub>i</sub>*<sup>2</sup> | 0.161 ± 0.015 | 0.221 ± 0.015 | 0.297 ± 0.016 |
| SMITEpro + EVOLVEpro | 1.91M (0.57%) | *w<sub>i</sub>* = *y<sub>i</sub>*<sup>2</sup> | 0.198 ± 0.015 | 0.248 ± 0.015 | 0.312 ± 0.015 |
| LoRA (*r* = 8) + EVOLVEpro | 1.91M (0.57%) | *w<sub>i</sub>* = 1 | 0.200 ± 0.014 | 0.259 ± 0.014 | 0.326 ± 0.014 |
| LoRA (*r* = 8) | 1.91M (0.57%) | *w<sub>i</sub>* = 1 | 0.206 ± 0.011 | 0.243 ± 0.012 | 0.287 ± 0.013 |
| SMITEpro [LoRA (*r* = 8)] | 1.91M (0.57%) | *w<sub>i</sub>* = *y<sub>i</sub>*<sup>2</sup> | 0.216 ± 0.012 | 0.236 ± 0.011 | 0.266 ± 0.013 |
| Last 2 blocks + EVOLVEpro | 23.12M (6.94%) | *w<sub>i</sub>* = \|*y<sub>i</sub>*\| | 0.280 ± 0.016 | 0.312 ± 0.015 | 0.345 ± 0.014 |
| Last 2 blocks | 23.12M (6.94%) | *w<sub>i</sub>* = \|*y<sub>i</sub>*\| | 0.345 ± 0.016 | 0.326 ± 0.015 | 0.310 ± 0.014 |
| Last 2 blocks | 23.12M (6.94%) | *w<sub>i</sub>* = 1 | **0.402 ± 0.018** | **0.406 ± 0.017** | **0.406 ± 0.016** |
| **B. Top 1% enrichment (***N* = 20**)** |  |  |  |  |  |
| LoRA (*r* = 8) | 1.91M (0.57%) | *w<sub>i</sub>* = 1 | 1.23 ± 0.18 | 1.65 ± 0.20 | 1.56 ± 0.32 |
| Last 2 blocks | 23.12M (6.94%) | *w<sub>i</sub>* = 1 | 2.39 ± 0.36 | 2.24 ± 0.31 | 2.54 ± 0.32 |
| Last 2 blocks | 23.12M (6.94%) | *w<sub>i</sub>* = \|*y<sub>i</sub>*\| | 3.41 ± 0.42 | 3.30 ± 0.38 | 3.19 ± 0.34 |
| LoRA (*r* = 8) + EVOLVEpro | 1.91M (0.57%) | *w<sub>i</sub>* = 1 | 3.52 ± 0.58 | 3.25 ± 0.48 | 3.20 ± 0.48 |
| Last 2 blocks | 23.12M (6.94%) | *w<sub>i</sub>* = *y<sub>i</sub>*<sup>2</sup> | 3.73 ± 0.62 | 3.87 ± 0.52 | 4.36 ± 0.55 |
| SMITEpro [LoRA (*r* = 8)] | 1.91M (0.57%) | *w<sub>i</sub>* = *y<sub>i</sub>*<sup>2</sup> | 3.73 ± 0.54 | 3.99 ± 0.52 | 4.60 ± 0.49 |
| Last 2 blocks + EVOLVEpro | 23.12M (6.94%) | *w<sub>i</sub>* = \|*y<sub>i</sub>*\| | 4.36 ± 0.54 | 4.50 ± 0.52 | 4.42 ± 0.53 |
| Last 2 blocks + EVOLVEpro | 23.12M (6.94%) | *w<sub>i</sub>* = *y<sub>i</sub>*<sup>2</sup> | 4.38 ± 0.61 | 4.43 ± 0.59 | 5.18 ± 0.67 |
| SMITEpro + EVOLVEpro | 1.91M (0.57%) | *w<sub>i</sub>* = *y<sub>i</sub>*<sup>2</sup> | **4.64 ± 0.61** | **4.57 ± 0.57** | **5.53 ± 0.63** |

### Site-Partitioned Correlation and the Depletion Effect

In experimental campaigns guided by a zero-shot screen, initial training variants are not sampled uniformly at random. Instead, zero-shot selection preferentially targets the most mutationally tolerant and functionally promising residues. As the training set size (*K*) increases, this selection bias systematically alters the definition of the unseen-site partition. Expanding *K* transfers high-fitness positions into the seen-site partition, effectively depleting the remaining unseen pool of beneficial variants (with mean normalized fitness dropping from +0.07 at *K* = 16 to −0.04 at *K* = 128). By *K* = 128, the unseen partition in shorter or partially sampled proteins becomes small and is dominated by conserved, deleterious positions where functional variation approaches experimental assay noise.

Evaluating rank correlation within the unseen and seen partitions separately obscures how the model calibrates predictions between these two groups. Because of this between-group separation, a model can exhibit declining correlation within the progressively depleted unseen-site bucket at large *K* even as its correlation and hit discovery across the complete held-out library improve monotonically. This occurs because the model accurately ranks the enriched seen-site variants globally above the depleted unseen-site pool. For this reason, we restricted the primary main-text site-partitioned comparison (Figure 2B) to *K* ≤ 64, where unseen sites still constitute an average of at least 75% of all mutated positions and retain sufficient functional dynamic range. Ultimately, this pool depletion effect underscores why subgroup metrics conditioned on unsampled residues must be interpreted alongside unpartitioned full-library discovery metrics (Figure 3) and prospective experimental validation (Figure 4).

To demonstrate this across the complete *K* = 16 to 128 trajectories, we evaluated Spearman’s rank correlation (*ρ*) separately on unseen sites (positions absent from the training set; Figure 1A), seen sites (positions where another substitution was included in the training set; Figure 1B), and all held-out sites combined (Figure 1C). While selection-induced depletion suppresses standalone SMITEpro’s apparent within-partition correlation on the remaining unseen sites at large *K*, SMITEpro accurately recognizes that the seen-site variants are superior. It places them high in the global predicted rankings (68th to 84th percentile vs. 52nd to 53rd percentile for EVOLVEpro). This accurate global sorting drives the steady improvement of the ensemble across the complete library as data scales from *K* = 16 to *K* = 128 (*ρ* = 0.19, 0.20, 0.25, and 0.31; Figure 1C), consistently outperforming EVOLVEpro at every *K*.

**Fig. 1:**
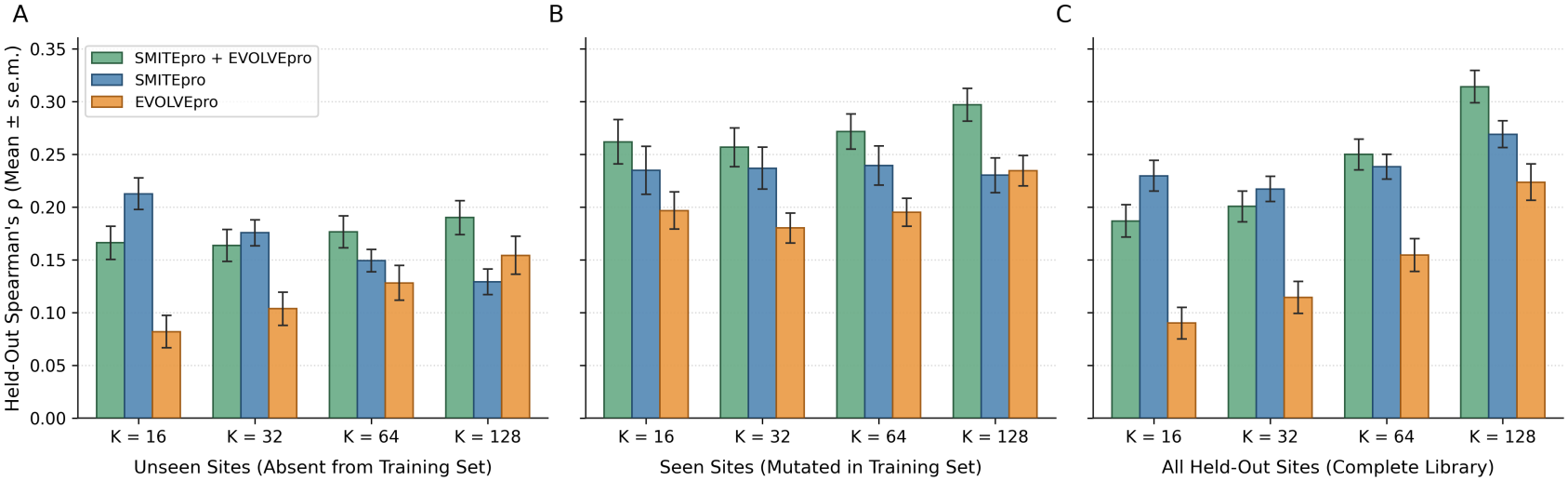
The SMITEpro + EVOLVEpro ensemble consistently outperforms EVOLVEpro across all training set sizes. Site-partitioned held-out Spearman’s rank correlation (*ρ* ± standard error) scaling over the 106 ProteinGym benchmark assays (≥ 100 mutated positions). (A) Unseen sites (positions absent from the *K*-variant training set). (B) Seen sites (positions where another substitution was included in the *K*-variant training set). (C) All held-out sites combined across the complete unscreened library.

### Prospective HpaB Ensemble Candidates vs. Prior Training Mutants

To place the prospective 20-variant ensemble screens (Figure 4) in the context of the experimental training data available on each parental HpaB background [34], Figure 2 overlays all single-amino-acid substitutions present in the training set on each of the six backgrounds alongside the 119 prospectively assayed ensemble candidates. On the wild-type background (Round 1), the training set contained 329 previously measured zero-shot single substitutions (including A199P at 5.37× WT, G295T at 5.28× WT, H454Q at 2.79× WT, I29V at 2.43× WT, and H372P at 1.80× WT), all of which were excluded from the unscreened candidate pool. On the evolved backgrounds, the training set contained rational combinations of those initial hits: 5 single-mutant steps on A199P (Round 2, led by I29V at 13.38× WT), 3 on I29V+A199P (Round 3, led by L303H at 18.14× WT), 2 on I29V+A199P+D354K (Round 4, led by G122A at 8.91× WT), 0 on I29V+A199P+D354K+G122A (Round 5), and 6 on I29V+A199P+D354K+H454Q+H372P (Round 6, led by S237C at 42.80× WT and T114S at 41.90× WT). Searching only the remaining unscreened sequence space, the SMITEpro + EVOLVEpro ensemble discovered novel substitutions that exceeded every prior training single mutant in Rounds 3, 4, and 5 and matched the top prior stacked variant in Round 6 (A8R at 42.49× WT).

**Fig. 2:**
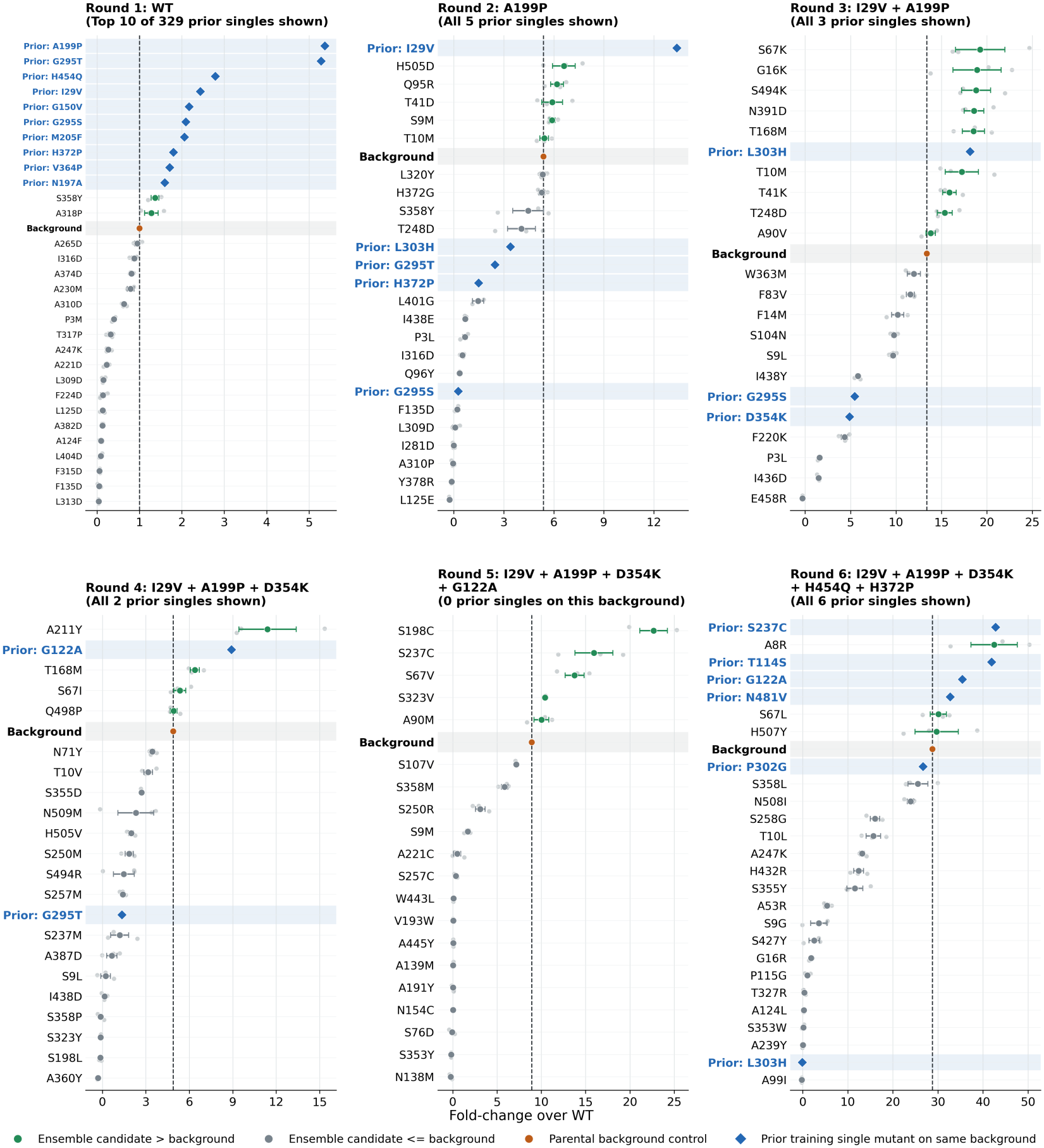
The SMITEpro + EVOLVEpro ensemble discovers novel HpaB mutations that exceed or match top prior training variants across evolved backgrounds. Green and gray circles (±standard error, with light gray replicate dots) show the 119 prospectively assayed ensemble candidates above or at/below the matched parental background (orange circle and vertical dashed line). Blue diamonds with shaded rows mark single-amino-acid substitutions on the same parental background that were already present in the training set (top 10 of 329 prior WT single mutants shown in Round 1; all prior single mutants shown in Rounds 2–6).

## References

[1] Packer, M. S. & Liu, D. R. Methods for the directed evolution of proteins. Nature Reviews Genetics 16, 379–394 (2015).

[2] Selzer, T., Albeck, S. & Schreiber, G. Rational design of faster associating and tighter binding protein complexes. Nature Structural Biology 7, 537–541 (2000).

[3] Wang, X., Ni, D., Liu, Y. & Lu, S. Rational design of peptide-based inhibitors disrupting protein-protein interactions. Frontiers in Chemistry 9, 682675 (2021).

[4] Yang, K. K., Wu, Z. & Arnold, F. H. Machine-learning-guided directed evolution for protein engineering. Nature Methods 16, 687–694 (2019).

[5] Wu, Z., Kan, S. J., Lewis, R. D., Wittmann, B. J. & Arnold, F. H. Machine learning-assisted directed protein evolution with combinatorial libraries. Proceedings of the National Academy of Sciences 116, 8852–8858 (2019).

[6] Barrozo, A., Borstnar, R., Marloie, G. & Kamerlin, S. C. L. Computational protein engineering: bridging the gap between rational design and laboratory evolution. International Journal of Molecular Sciences 13, 12428–12460 (2012).

[7] Yang, J. et al. Active learning-assisted directed evolution. Nature Communications 16, 714 (2025).

[8] Chu, H. Y. et al. Accurate top protein variant discovery via low-N pick-and-validate machine learning. Cell Systems 15, 193–203 (2024).

[9] Riesselman, A. J., Ingraham, J. B. & Marks, D. S. Deep generative models of genetic variation capture the effects of mutations. Nature Methods 15, 816–822 (2018).

[10] Tran, V. Q. et al. Rapid directed evolution guided by protein language models and epistatic interactions. Science 392, eaea1820 (2026).

[11] Rao, R. et al. Evaluating protein transfer learning with TAPE. Advances in Neural Information Processing Systems 32 (2019).

[12] Meier, J. et al. Language models enable zero-shot prediction of the effects of mutations on protein function. Advances in Neural Information Processing Systems 34, 29287–29303 (2021).

[13] Lin, Z. et al. Evolutionary-scale prediction of atomic-level protein structure with a language model. Science 379, 1123–1130 (2023).

[14] Notin, P. et al. Tranception: protein fitness prediction with autoregressive transformers and inference-time retrieval. International Conference on Machine Learning 16990–17017 (2022).

[15] Notin, P. et al. TranceptEVE: Combining family-specific and family-agnostic models of protein sequences for improved fitness prediction. bioRxiv 2022–12 (2022).

[16] Fournier, Q. et al. Protein language models: is scaling necessary? bioRxiv 2024–09 (2024).

[17] Gelman, S. et al. Biophysics-based protein language models for protein engineering. bioRxiv 2024–03 (2025).

[18] Shroff, R. et al. Discovery of novel gain-of-function mutations guided by structure-based deep learning. ACS Synthetic Biology 9, 2927–2935 (2020).

[19] Goverde, C. A. et al. Computational design of soluble and functional membrane protein analogues. Nature 631, 449–458 (2024).

[20] Su, J., et al. SaProt: Protein language modeling with structure-aware vocabulary. International Conference on Learning Representations (2024). URL https://openreview.net/forum?id=6MRm3G4NiU.

[21] Heinzinger, M., et al. Bilingual language model for protein sequence and structure. NAR Genomics and Bioinformatics 6, lqae150 (2024).

[22] Cheng, P. et al. Zero-shot prediction of mutation effects with multimodal deep representation learning guides protein engineering. Cell Research 34, 630–647 (2024).

[23] Ouyang-Zhang, J. et al. Distilling structural representations into protein sequence models. bioRxiv 2024–11 (2024).

[24] Hayes, T. et al. Simulating 500 million years of evolution with a language model. Science eads0018 (2025).

[25] Woolley, P. R., Feller, A. L., Ellington, A. D. & Wilke, C. O. Inherent limitations of zero-shot mutation prediction in protein engineering. bioRxiv 2026.06.04.730121 (2026).

[26] Berry, S. P., Gaudet, R. & Marks, D. S. Differences between protein fitness models can be used to design variants of altered specificity. bioRxiv 2026–06 (2026).

[27] Jiang, K. et al. Rapid in silico directed evolution by a protein language model with EVOLVEpro. Science 387, eadr6006 (2025).

[28] Biswas, S., Khimulya, G., Alley, E. C., Esvelt, K. M. & Church, G. M. Low-N protein engineering with data-efficient deep learning. Nature Methods 18, 389–396 (2021).

[29] Jawaid, M. Z., et al. Improving few-shot learning-based protein engineering with evolutionary sampling. arXiv:2305.15441 (2023).

[30] Randall, J. R., Vieira, L. C., Wilke, C. O. & Davies, B. W. Deep mutational scanning and machine learning for the analysis of antimicrobial-peptide features driving membrane selectivity. Nature Biomedical Engineering 8, 842–853 (2024).

[31] Hua, H., Li, X., Dou, D., Xu, C.-Z. & Luo, J. Improving pretrained language model fine-tuning with noise stability regularization. IEEE Transactions on Neural Networks and Learning Systems 36, 1898–1910 (2025).

[32] Candido, S. et al. Language modeling materializes a world model of protein biology. bioRxiv 2026–06 (2026).

[33] Notin, P. et al. ProteinGym: Large-scale benchmarks for protein fitness prediction and design. Advances in Neural Information Processing Systems 36, 64331–64379 (2023).

[34] Gutierrez, D., Madrigal Harrison, I., Feller, A. & Ellington, A. D. Combining machine learning and directed evolution for optimization of a monooxygenase. bioRxiv (2026). URL 10.64898/2026.07.31.742090.

[35] Feller, A. L., Ellington, A. D. & Wilke, C. O. StabilityArc: Decoding protein sequence embeddings into generalizable stability landscapes. NeurIPS, RPS Workshop (2026). URL https://openreview.net/pdf?id=5EpT3EkJ7E.

[36] Tokuriki, N. & Tawfik, D. S. Stability effects of mutations and protein evolvability. Current Opinion in Structural Biology 19, 596–604 (2009).

[37] Hu, E. J., et al. LoRA: Low-rank adaptation of large language models. International Conference on Learning Representations (2022). URL https://openreview.net/forum?id=nZeVKeeFYf9.

[38] Wei, T., Cheng, B.-Y. & Liu, J.-Z. Genome engineering Escherichia coli for L-DOPA overproduction from glucose. Scientific Reports 6, 30080 (2016).

[39] Gilmour, A. R., et al. Directed evolution of L-DOPA sensing and production enables efficient incorporation of an expanded genetic code into proteins. bioRxiv (2025).

[40] Didi, K. et al. Flip2: Expanding protein fitness landscape benchmarks for real-world machine learning applications. bioRxiv 2026–02 (2026).

[41] Wittmann, B. J., Yue, Y. & Arnold, F. H. Informed training set design enables efficient machine learning-assisted directed protein evolution. Cell Systems 12, 1026–1045.e7 (2021).

[42] Groth, P. M., Kerrn, M. H., Olsen, L., Salomon, J. & Boomsma, W. Kermut: Composite kernel regression for protein variant effects. Advances in Neural Information Processing Systems 37 (2024). URL https://proceedings.neurips.cc/paper_files/paper/2024/hash/34547650b2ca69d91f3b3c3ae8b21962-Abstract-Conference.html.

[43] Notin, P., Weitzman, R., Marks, D. & Gal, Y. Proteinnpt: Improving protein property prediction and design with non-parametric transformers. Advances in neural information processing systems 36, 33529–33563 (2023).

[44] Zhao, J., Zhang, C. & Luo, Y. Contrastive fitness learning: Reprogramming protein language models for low-n learning of protein fitness landscape. International Conference on Research in Computational Molecular Biology 470–474 (2024).

[45] Laine, E., Karami, Y. & Carbone, A. Gemme: a simple and fast global epistatic model predicting mutational effects. Molecular biology and evolution 36, 2604–2619 (2019).

[46] Frazer, J. et al. Disease variant prediction with deep generative models of evolutionary data. Nature 599, 91–95 (2021).

[47] Rao, R. M. et al. Msa transformer. International conference on machine learning 8844–8856 (2021).

[48] Diaz, D. J. et al. Stability oracle: a structure-based graph-transformer framework for identifying stabilizing mutations. Nature Communications 15, 6170 (2024).

[49] Delgado, J. et al. Foldx force field revisited, an improved version. Bioinformatics 41, btaf064 (2025).

[50] Dieckhaus, H., Brocidiacono, M., Randolph, N. Z. & Kuhlman, B. Transfer learning to leverage larger datasets for improved prediction of protein stability changes. Proceedings of the national academy of sciences 121, e2314853121 (2024).

[51] Gribskov, M., McLachlan, A. D. & Eisenberg, D. Profile analysis: detection of distantly related proteins. Proceedings of the National Academy of Sciences 84, 4355–4358 (1987).

[52] Srivastava, N., Hinton, G., Krizhevsky, A., Sutskever, I. & Salakhutdinov, R. Dropout: A simple way to prevent neural networks from overfitting. Journal of Machine Learning Research 15, 1929–1958 (2014). URL http://jmlr.org/papers/v15/srivastava14a.html.

[53] Zhang, H., Qiu, S., Duan, X. & Zhang, M. Token drop mechanism for neural machine translation. Proceedings of the 28th International Conference on Computational Linguistics 4298–4303 (2020).

